# Parallel disinhibitory and inhibitory circuits control aversive stimulus-evoked cortical activity

**DOI:** 10.64898/2026.12.08.772422

**Authors:** Bence Barabás, Dániel Magyar, Tibor Andrási, Mária R. Karlócai, Petra Nagy-Pál, Judit M. Veres, Norbert Hájos

## Abstract

The current circuit model posits that aversive stimuli initially activate disinhibitory circuits in cortical networks. A key consequence of this activation is the facilitation of pyramidal cell spiking receiving subcortical inputs that convey information relevant to the current situation. However, if not counterbalanced, disinhibition could theoretically produce runaway excitation in recurrent excitatory circuits. We therefore hypothesized that GABAergic interneurons that inhibit pyramidal cells are activated in parallel with disinhibitory interneurons to control aversive stimulus-evoked spiking during the earliest stage of signal processing. Here, we sought to identify these interneurons. First, we performed visually guided juxtacellular recordings in the Fr2 frontal cortex of anesthetized mice, followed by identification of the recorded interneurons. We found that, in addition to disinhibitory VIP interneurons, chandelier cells and layer 1 interneurons were among the first interneuron types excited by electrical shocks. Recordings in awake, head-fixed mice largely confirmed these findings but also revealed greater response diversity within each interneuron group. Finally, we optogenetically inhibited distinct interneuron types during aversive stimulus presentation. Inhibiting VIP interneurons decreased spiking in shock-excited neurons in Fr2, whereas inhibiting layer 1 interneurons increased it. In contrast, inhibiting parvalbumin interneurons had mixed effects, increasing spiking in some shock-excited neurons and decreasing it in others. Thus, our results demonstrate that aversive stimulation rapidly activates disinhibitory and inhibitory circuits in parallel. Because aversive stimuli excite large populations of neurons across cortical areas, this “tug-of-war” mechanism of spike control may represent a general operating principle of cortical networks during the initial stage of signal processing.

**Significance statement:** Aversive events rapidly alter activity across the cortex, but how cortical circuits control this response is unclear. One prevailing model emphasizes disinhibition, which facilitates the firing of neurons processing salient inputs. We show that aversive stimulation also rapidly recruits interneurons that inhibit cortical neurons. In mouse frontal cortex, suppressing VIP interneurons reduced shock-evoked spiking, whereas suppressing layer 1 interneurons increased it. Suppressing parvalbumin interneurons increased spiking in some neurons and decreased it in others. These findings reveal that inhibitory and disinhibitory circuits act in parallel from the earliest stage of aversive-signal processing. Their opposing effects may allow cortical networks to respond strongly to an aversive event while controlling the extent of excitation.

## Introduction

Detecting and processing salient signals are critical for generating adaptive behavioral responses in both rewarding and aversive situations. A key consequence of exposure to behaviorally relevant stimuli is a transition to a brain state that enhances salient-signal processing within cortical structures. Because abnormalities in salient signal-driven cortical processing are implicated in mental disorders such as schizophrenia, autism spectrum disorder, and attention-deficit disorders (Kapur, 2003; Tegelbeckers et al., 2015; Liddle et al., 2016; Godefroid and Wiersema, 2017; Abrams et al., 2019), understanding how behaviorally relevant external signals alter cortical operations is critical under both physiological and pathological conditions.

Aversive stimuli, such as electrical shocks, evoke widespread, stereotyped firing activity within cortical circuits: distinct neuronal populations show increased or decreased spiking, whereas others show no change (Park and Moghaddam, 2017; Corder et al., 2019; Del Arco et al., 2020; Ramos-Prats et al., 2022; Acuna et al., 2023). One cortical cell type that is consistently excited by salient stimuli during the initial phase of signal processing is the GABAergic interneuron expressing vasoactive intestinal polypeptide (VIP) (Krabbe et al., 2019; Ramos-Prats et al., 2022; Szadai et al., 2022). A unique feature of these inhibitory cells is their selective innervation of other interneurons, which was first described in the hippocampus (Acsády et al., 1996; Hájos et al., 1996) and subsequently confirmed in other cortical structures (Pi et al., 2013; Rhomberg et al., 2018). Salient stimulus-triggered excitation of VIP interneurons results in transient disinhibition of pyramidal cells, which facilitates plasticity and/or information coding (Pi et al., 2013; Krabbe et al., 2019; Turi et al., 2019). A recent study provided further evidence that salient stimuli activate VIP interneurons across dozens of cortical areas (Szadai et al., 2022). The main targets of VIP interneurons in cortical networks are somatostatin (SST)-expressing interneurons and, to a lesser extent, parvalbumin (PV)-expressing basket cells (Acsády et al., 1996; Pfeffer et al., 2013; Pi et al., 2013). SST interneurons innervate the distal dendrites of pyramidal cells, whereas PV basket cells target their somata and proximal dendrites (Freund and Buzsáki, 1996; Miles et al., 1996; Karube et al., 2004; Wang et al., 2004). Thus, VIP interneuron activity can disinhibit the entire somatodendritic surface of pyramidal cells by suppressing the firing of SST and PV interneurons.

In highly recurrent excitatory circuits, such as cortical networks, reduced inhibition from SST and PV interneurons could theoretically lead to runaway excitation during the processing of strong subcortical inputs conveying salient information unless it is counterbalanced (Tsodyks et al., 1997; Ahmadian et al., 2013). However, GABAergic interneurons that are activated alongside VIP interneurons by salient stimuli and inhibit stimulus-excited neurons during the earliest stage of signal processing have not been identified. In this study, we sought to identify the inhibitory interneurons that actively counterbalance disinhibition.

We first examined aversive stimulus-evoked spiking in three cortical structures, the frontal cortex, medial prefrontal cortex, and basolateral amygdala, of awake, head-fixed mice using acute silicon-probe recordings. In each area, distinct groups of neurons were excited, inhibited, or unresponsive following tail shocks, although the proportions of these groups differed among the structures investigated. Next, recordings from identified interneurons revealed that, in addition to VIP interneurons, chandelier cells (ChCs) and layer 1 interneurons were rapidly and robustly excited by aversive stimuli. Finally, we demonstrated that inhibiting VIP interneurons decreased shock-evoked neuronal activity, whereas inhibiting layer 1 interneurons increased shock-evoked firing in the frontal cortex. Inhibition of PV interneurons, however, had a dual effect: most neurons activated by shocks showed a further increase in spiking, whereas others showed decreased spiking. These results indicate that disinhibition and inhibition act in parallel to control aversive stimulus-evoked spiking through a “tug-of-war” mechanism during the earliest stage of signal processing. This coordinated control may help shift cortical networks into a state that supports effective information processing.

## Materials and Methods

### Animals

All experiments were approved by Indiana University Bloomington Institutional Animal Care and Use Committee, and all procedures involving animals were performed according to methods approved by Hungarian legislation (1998 XXVIII. section 243/1998, renewed in 40/2013.) and institutional guidelines of ethical code. All procedures complied with the European Convention for the Protection of Vertebrate Animals used for Experimental and Other Scientific Purposes (Directive 86/609/CEE and modified according to the Directives 2010/63/EU). All effort was taken to minimize animal suffering and the number of animals used. Both sexes were involved in the experiments.

In this study, the mouse strains used were Ai6 (CAG-LSL-ZsGreen1; JAX stock no. 007906), Ai14 (CAG-LSL-tdTomato; JAX stock no. 007914), Vip-IRES-Cre (JAX stock no. 010908), Pvalb-IRES-Cre (JAX stock no. 017320), Sst-IRES-Cre (JAX stock no. 013044), Vipr2-IRES2-Cre-D (JAX stock no. 031332), Ndnf-IRES-Cre (JAX stock no. 030757), Nkx2.1-CreERT2 (JAX stock no. 014552), Rosa26-LSL-Flpo (JAX stock no. 028584), Chat-IRES-Cre (JAX stock no. 006410), and BAC-Npy-Cre (MMRRC stock no. 034810-USD). The BAC-Cck-GfpPcoIN line was described by Vereczki et al. (2021). The offspring from the following crosses were used: Vip-IRES-Cre × BAC-Cck-GfpPcoIN, BAC-Npy-Cre × BAC-Cck-GfpPcoIN, Vip-IRES-Cre × Ai6, Pvalb-IRES-Cre × Ai6, Nkx2.1-CreERT2 × Rosa26-LSL-Flpo, and BAC-Npy-Cre × Ai6 that were generated in the Medical Gene Technology Unit of HUN-REN IEM. The offspring of Vip-IRES-Cre × Ai14 and Sst-IRES-Cre × Ai14 crosses were generated in the Gill Institute for Neuroscience vivarium.

To target ChCs and L1 NPY interneurons for juxtacellular recordings, we used offspring from the Nkx2.1-CreERT2 × LSL-Flpo and BAC-Npy-Cre × BAC-Cck-GfpPcoIN / BAC-Npy-Cre × Ai6 crosses, respectively. In these mice, interneurons were sparsely labeled, allowing juxtacellular recordings but preventing us from testing their roles in shock-evoked spike responses. Therefore, we used Vipr2-Cre and Ndnf-Cre mice for awake, head-fixed recordings, which allowed us to target a larger number of interneurons in each category.

### AAVs and their injection

To label ChCs in the Fr2 cortex for visually guided juxtacellular recordings, double transgenic offspring were generated by crossing Nkx2.1-CreERT2 males with LSL-Flpo females. Newborn offspring received an intraperitoneal tamoxifen injection (0.25 mg/pup) at P0 (Taniguchi et al., 2013; Wang et al., 2019) to induce Cre recombinase expression specifically in Nkx2.1-positive cells, which excises the stop codon upstream of the FLP promoter. These mice then were injected with AAV5-EF1a-fDIO-eYFP in the Fr2 cortex at P35-40.

For combined optogenetics with silicon probe recordings, AAVs were injected into the Fr2 cortex using a glass pipette bent into an “L” shape and the injection (and later the recording) was achieved from the side. This approach preserves the integrity of the skull above the Fr2 cortex. Specifically, we pulled the glass pipettes, then with a heat source, we heated the base of the taper of the capillary to its melting point and carefully bent it at a 90-degree angle. The resulting L-shaped pipette maintains the same flow capacity as a standard pipette while enabling access to the Fr2 cortex from the side of the skull. Using a dental bur a hole was drilled at the most lateral part of the skull 2 mm anterior from bregma, where the “L” shaped glass capillary containing the viral vector was inserted. AAVs (4 x 80-150 nl/total volume) were injected under pressure using a pneumatic microinjector (Drummond Scientific Company, Nanoject III), injection time 5-10 minutes (AP: +1.7, ML: 0.7–1.0, DV: −0.2 to −0.5 mm). After 4-5 weeks following the AAV injection, in vivo electrophysiological recordings were conducted. The following AAVs were used in this study: AAV5-Ef1a-fDIO-EYFP (UNC), AAV-Ef1a-DIO-ChRmine-mScarlet-WPRE (gift from Karl Deisseroth; http://n2t.net/addgene:130998; RRID: Addgene_130998; Addgene viral prep # 130998-AAV5), AAV5-FLEX-ArchT-tdTomato (gift from Edward Boyden; http://n2t.net/addgene:28305; RRID :Addgene_28305; Addgene viral prep # 28305-AAV5), AAV8-CAG-FLEX-eGFP (gift from Hongkui Zeng; http://n2t.net/addgene:51502; RRID: Addgene_51502; Addgene viral prep # 51502-AAV8) and AAV1-hSyn-DIO-mCherry (gift from Bryan Roth; http://n2t.net/addgene: 50459; RRID: Addgene_50459; Addgene viral prep # 50459-AAV1).

For transcranial illumination, a 400 µm optic fiber (Thorlabs, Germany) was placed above the skull over Fr2 (AP: +1.7, ML: 0.85 mm). The headplate and the fiber were fixed with dental cement. After surgery, mice recovered for 7–10 days and were habituated to head-fixation.

### *In vivo* juxtacellular recordings

For visually guided juxtacellular recordings performed under urethane anesthesia (i.p., 0.65 -1.2 g/kg), a cranial window (∼1–2 mm²) was opened above the Fr2 cortex using a precision drill (Foredom). A drop of warm agarose (Agarose High EEO, ∼45 °C Sigma-Aldrich, A4018) was applied and partially covered with glass coverslip, leaving part of the window accessible for pipette entry. The coverslip was glued to the skull, and the chamber created around the cranial window was filled with Ringer’s solution or saline to prevent drying. Recording pipettes for juxtacellular recordings were pulled using a Sutter P-1000 puller and had a resistance between 10–15 MΩ. After surgical preparation, mice were positioned in a stereotaxic frame (Thorlabs) under a two-photon microscope (Femtonics Ltd or Bruker Nano, Inc.). Electrical stimuli (0.7 mA, 2 ms) were delivered to the left hind paw through two wires placed 1 cm apart. Stimuli were controlled by Spike2 software (Cambridge Electronic Design, CED) and delivered every 30 s for a total of 20 trials. Recording pipettes were filled with 3–4% Neurobiotin (Vector Laboratories, VEC.SP-1120-50) in 0.5 M NaCl and supplemented with Alexa-488 or Alexa-594 (Invitrogen, 25-125 μM) for visualization. Pipettes were guided using Luigs & Neumann micromanipulators, and a ground electrode was placed in the saline surrounding the craniotomy to reduce noise. The pipette was guided toward the brain using a 4× objective and then targeted to fluorescent neurons under a 20× objective. To minimize tissue damage, lateral repositioning was performed in agarose, and only micrometer-scale adjustments were made within the brain. Recordings were obtained using a Multiclamp 700B amplifier (Molecular Devices) and signals were filtered at 10 kHz (Bessel filter) and digitized at 50 kHz with Micro1401 AD converter (CED). Data was collected and analyzed using Spike2. Once stable spikes were detected, recordings were initiated with a 3-minute baseline period followed by electrical stimulation (10-20 shocks over 10 minutes, 0.7 mA). After recordings, neurons were labeled with Neurobiotin using incremental current pulses until membrane rupture allowed tracer diffusion. Typically, 3–4 neurons were recorded and labeled per animal. The positions of recorded neurons were documented for subsequent anatomical identification. At the end of the experiments, mice were transcardially perfused with 0.9% NaCl for 1-2 minutes followed by a fixative solution containing 4% paraformaldehyde (Sigma-Aldrich, 441244) in 0.1 M PB, pH 7.4, for 30 min. Coronal sections (80 µm thick) were prepared from the tissue blocks containing the Fr2 cortex using a Leica VT1000S vibratome (Leica Microsystems). After thorough wash-out, sections were stored in a cryoprotectant antifreeze solution composed of glycerol, ethylene glycol, distilled H_2_O, and PBS (3:3:3:1 volume ratio) at -20°C until further processing. All chemicals were purchased from SIGMA or Tocris.

#### Analysis of juxtacellularly recorded spike responses

Population analyses were performed using custom MATLAB scripts (MATLAB R2024b; The MathWorks, Inc.) and a “cell data” structure, which contained spike and stimulus timestamps, obtained from each individual juxtarecording using Spike2 (CED), together with cell-type annotations and animal genotypes. For each cell, raw firing-rate peri-stimulus time histograms (PSTHs) and z-scored PSTHs were calculated. PSTHs were calculated from spikes aligned to stimulus onset over a −10 to +10 s window using 1-ms bins. Spike counts were pooled across trials and divided by the number of trials and bin duration to obtain firing rates in Hz. PSTHs were smoothed with a 101-bin Gaussian window, corresponding to 101 ms, followed a 50-bin temporal-shift correction. Z-scores were calculated from the mean and standard deviation of the smoothed PSTH during the −10 to 0 s baseline; standard deviations below 10⁻⁶ were replaced by 10⁻⁶. Response classification and response parameters were derived from the raw and z-scored PSTHs. Responses were classified as excited or inhibited based on the change in mean z-score from pre- to post-stimulus, normalized to the absolute value of the mean pre-stimulus z-score. A normalized change of ≥ +30% was classified as excitation, whereas a change of ≤ −30% was classified as inhibition. For VIP interneurons, NPY interneurons and ChCs, an additional criterion was applied: cells were classified as excited when the peak post-stimulus z-score exceeded 3 within the corresponding post-stimulus classification window; otherwise, they were classified as non-responsive. Spontaneous firing rate was calculated as the number of spikes occurring outside stimulus-associated response periods divided by the remaining recording duration. For each stimulus, the interval from stimulus onset through 10 s after stimulation was excluded and overlapping exclusion intervals were merged before calculating the available recording time. Response onset and offset were determined within the first 10 s after stimulus onset. For excited cells, the detection threshold was defined as one-third of the maximum post-stimulus z-score within this interval. Response onset was defined as the first time-point at which the z-score reached this threshold. Response offset was defined as the beginning of the first continuous 1-s period during which the z-score remained below threshold. If the response did not remain below threshold for at least 1 s within the analysis window, the end of the 10-s window was used as the response offset. Response duration was calculated as the interval between response onset and offset. Excitatory response magnitude was calculated from the raw firing-rate PSTH and expressed in Hz. For each cell, the mean firing rate between response onset and offset was calculated, and the mean firing rate during the 10 s preceding stimulus onset was subtracted to obtain the baseline-corrected response magnitude.

### Immunohistochemistry

Sections were washed three times for 20 minutes each in 0.1 M phosphate buffer (PB), followed by three additional 20-minute washes in Tris-buffered saline (TBS). Sections containing all but SST interneurons were incubated overnight at room temperature with streptavidin-Cy3 (Invitrogen, Thermo Fisher Scientific; catalog no. 434315; 1:5000). SST interneuron-containing sections were incubated with streptavidin-A488 (Invitrogen, Thermo Fisher Scientific; catalog no. S11223; 1:5000). Streptavidin conjugates were diluted in TBS containing 0.5% Triton X-100 and sodium azide. After incubation, sections were washed three times for 20 minutes in TBS, followed by a final wash in 0.1 M PB.

For additional immunostaining, streptavidin-stained sections were washed three times for 10 minutes in 0.1 M PB and incubated for 30 minutes in blocking solution containing 10% normal donkey serum (NDS, Vector Laboratories) and 0.5% Triton X-100 (Acros Organics) in 0.1 M PB. PV interneuron-containing sections were incubated with mouse anti-Kv2.1 (Neuromab; catalog no. 75-014; RRID: AB_10673392; 1:1000), followed by Alexa Fluor 647-conjugated donkey anti-mouse antibody (Jackson ImmunoResearch; 1:500). VIP-CCK-GFP, VIP-ChAT and VIP-Nkx2.1 interneuron-containing sections were incubated with rabbit anti-VIP (ImmunoStar; catalog no. 20077; RRID: AB_572270; 1:20000), followed by Alexa Fluor 647-conjugated donkey anti-rabbit antibody (Jackson ImmunoResearch; 1:500). While VIP-ChAT interneuron-containing sections were also incubated with rabbit anti-proCCK (Frontier Institute; catalog no. CCK-pro-Rb; RRID: AB_2571674: 1:1000) in separate staining, followed by Alexa Fluor 647-conjugated donkey anti-rabbit antibody (Jackson ImmunoResearch; 1:500). Primary antibodies were diluted in a solution containing 2% NDS, 0.5% Triton X-100, and 0.1 M sodium azide in 0.1 M PB and incubated for 24 hours at room temperature. Secondary antibodies were diluted in 1% NDS in 0.1 M PB and applied for 2 hours. Sections were mounted on glass slides and coverslipped using Vectashield mounting medium (Vector Laboratories).

### Histological imaging and anatomical mapping

All filled neurons were imaged using a C2 confocal laser-scanning microscope (Nikon Europe) with 4× (Plan Fluor NA=0.13 WD=17.2mm FOV=3215.36 µm) and 20× objectives (Plan Apo VC NA=0.75 WD=1 mm FOV=645.12 µm). Maximum-intensity projections were generated from the 20× image stacks and used to display representative neurons. Images acquired with the 4× objective were used to generate the histological map shown in Figure S1.

Anatomical coordinates were determined from the coronal brain slices using NIS software (Nikon Instruments Inc.). Mediolateral (ML) coordinates were measured relative to the midsagittal line, whereas dorsoventral (DV) coordinates were measured from the tissue surface along an axis perpendicular to the midsagittal line. Anteroposterior (AP) positions relative to bregma were estimated using the Paxinos Mouse Brain Atlas. For each neuron, identity, cell-type annotation, and AP, ML, and DV coordinates were exported to a spreadsheet. Anatomical distributions were plotted using custom MATLAB scripts.

For three-dimensional visualization in BrainMesh (https://github.com/Yaoyao-Hao/BrainMesh), stereotaxic coordinates were transformed, by a custom MATLAB script to approximate Allen Common Coordinate Framework (CCF) coordinates at a 10-µm voxel resolution. To align the stereotaxic depth axis with the Allen template, coordinates in the AP–DV plane were rotated by 25° about the ML axis. ML coordinates were subsequently reflected across the template midline (voxel 570) to position all cells in the left hemisphere. An offset of 290 voxels was added to the rotated DV coordinate to align the reconstructed positions with the cortical surface. The resulting coordinates, expressed as [AP, DV, ML] in 10-µm voxel units, were exported for three-dimensional visualization in BrainMesh.

### Reconstruction and analysis PV basket cell dendrites

Reconstruction and analysis of *in vivo* filled neurons were performed using Neurolucida 10.53 software (MBF Bioscience) on pictures taken from PV basket cells by using Nikon C2 microscope with CFI Super Plan Fluor 20x objective (xy: 0.31 µm/px, z step: 1 µm). (one PV basket cell was reconstructed from 3 to 5 consecutive sections). The properties of dendritic arbors, including lengths and Sholl analysis were determined using Neurolucida Explorer (MBF Bioscience). Values were corrected for shrinkage and flattening of the tissue (x-, y- and z-axis correction was 1.185).

### *In vivo* silicon probe recordings

#### Electrophysiology and Optogenetics

DiI-coated silicon probes (P1, H5, H10; Cambridge NeuroTech, UK) were inserted into Fr2, PFC, or BLA of awake, head-fixed mice. In Fr2, probes were inserted at an 80° angle; in PFC and BLA between 0 - 5° angle from medial to lateral. Recordings under anesthesia were performed using urethane at 0.65-1.2 g/kg dose (i.p., injected). Data were recorded at 30 kHz with an Intan RHD2000 system (Intan Technologies, USA), band-pass filtered (0.3–6 kHz), and spike sorted using Kilosort2.5 (Pachitariu et al., 2024), followed by manual curation in Phy 2.0.0 or 2.1.0 (https://github.com/cortex-lab/phy). Unit features were calculated with CellExplorer (Petersen et al., 2021). Duplicate units (highly coincident spikes with another unit) were excluded. Tail shocks (0.7 mA, 10 ms) were delivered with an inter-trial interval of 10 s (10–120 trials per session). Light from a 635 nm laser (10 mW/mm², CNI Laser) was delivered via optic fiber. For optotagging, 100 ms light pulses were used. For optogenetic inhibition, light was delivered for 2 s, starting 1 s before the shock; light-on and light-off trials were interleaved. In total, 2,757 single units were recorded in Fr2 across 100 sessions from 52 mice. Recordings in PFC (8 sessions, 8 mice), BLA (8 sessions, 8 mice), and Fr2 under anesthesia (8 sessions, 8 mice) yielded 418, 274, and 149 units, respectively.

#### Data Analysis

All analyses were done with custom scripts in Python 3.11 (NumPy, SciPy, pandas, matplotlib). Spikes were binned in 5 ms bins around stimulus onset. Each trial was smoothed with a causal half-Gaussian kernel (SD = 20 ms), trials were averaged, and the average was smoothed again with a causal half-Gaussian kernel (SD = 30 ms). Causal kernels were used so that spikes after stimulus onset did not spread into the pre-stimulus period; as a result, smoothed responses were slightly delayed. Firing rates were z-scored to the mean and SD of the trial-by-trial baseline firing rate (−2–0 s before shock; −0.5–0 s before light onset, to exclude preceding light pulses).

#### Shock response classification

Firing rate (FR) in the response window (0–0.2 s after shock) was compared to the baseline window (−0.5–0 s) across trials using Wilcoxon signed-rank test. Neurons with p < 0.05 were classified as excited or inhibited based on the direction of the change; all remaining neurons were classified as non-responsive. Response magnitude was the FR difference between the two windows.

#### Onset latency and response duration

Response periods of excited and inhibited neurons (Figures 1 and 3, Figure S4) were detected on the trial-averaged FR smoothed with a single causal half-Gaussian kernel (SD = 20 ms), relative to the neuron’s own baseline FR (−0.5–0 s). Response onset was the start of the first period of ≥ 50 ms in which FR was above 150% (excited neurons) or below 50% (inhibited neurons) of baseline FR; onset had to begin within 200 ms after the shock, the window used for classification. Response offset was the start of the first period of ≥ 50 ms after onset in which FR was back across this threshold (2 s if FR did not return). Onset latency was the response onset, and response duration was offset minus onset. Neurons without such a response period were excluded from latency and duration analyses, so both were measured on the same neurons; response magnitude was computed for all excited and inhibited neurons. A relative criterion was used instead of a z-score threshold because FR cannot fall below 0 Hz, so complete silencing of low-firing neurons does not reach a fixed negative z-score. Z-scored shock-response traces were used only for display. In the heatmaps, excited and inhibited neurons were sorted by response offset (Figure 1E, Figure S4A) or onset (Figure 4A); in Figure 1E and Figure S4A, non-responsive neurons were shown in random order. Latencies were not corrected for the smoothing delay.

**Figure 1.**
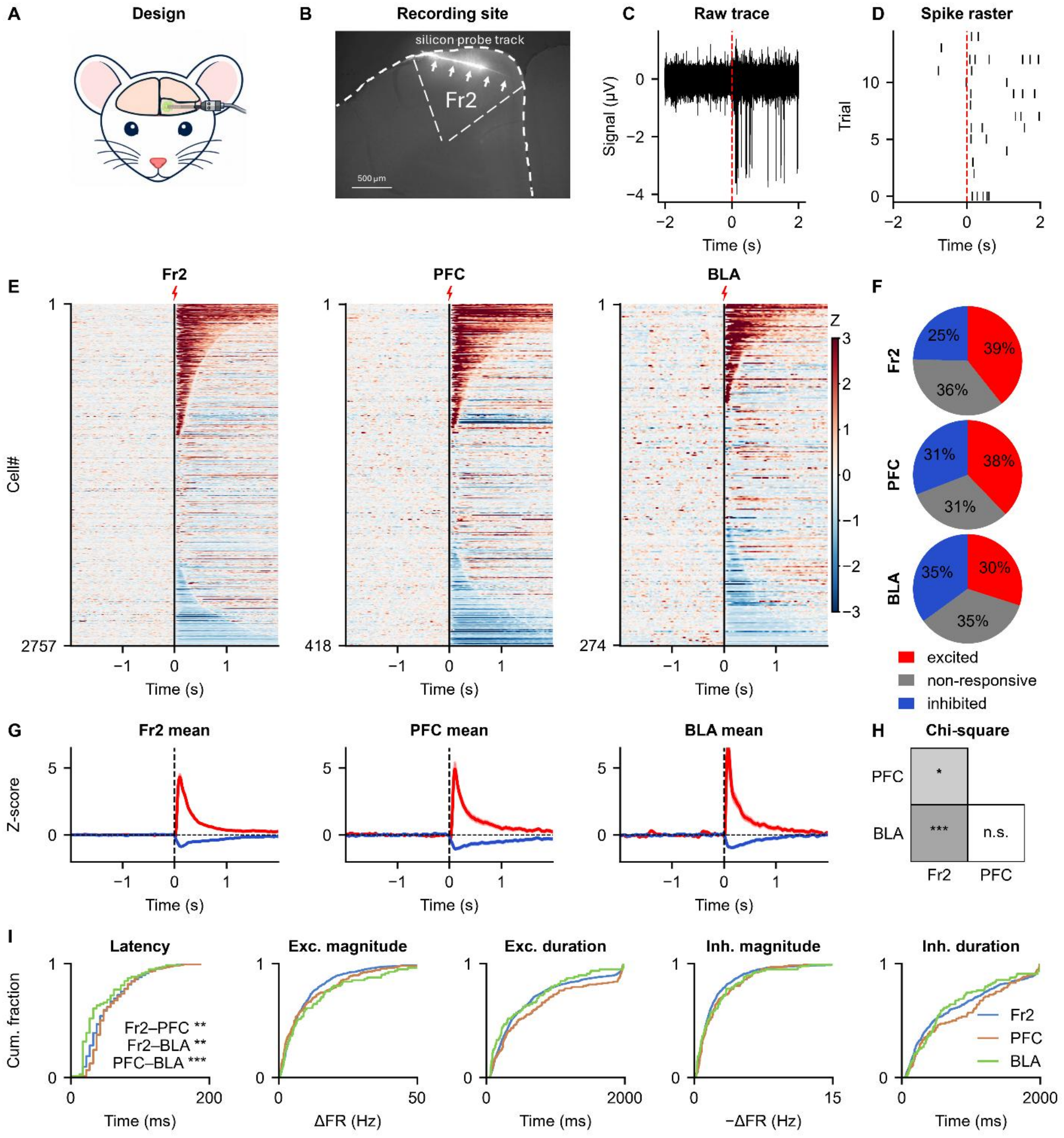
Shock-evoked spike responses of neurons in Fr2, PFC, and BLA. **(A)** Experimental setup schematic. **(B)** Representative image of the recording site in Fr2. **(C)** Example raw voltage traces of a Fr2 neuron (8 shock trials superimposed). Red dashed line indicates tail shock onset. **(D)** Spike raster of the same neuron (15 trials). **(E)** Z-scored heatmaps of shock responses in Fr2 (left), PFC (middle), and BLA (right) neurons, grouped into excited, non-responsive, and inhibited neurons. Excited and inhibited neurons were sorted by response offset; non-responsive neurons are shown in random order. Red signs indicate shock onset. **(F)** Proportions of excited (red), non-responsive (gray), and inhibited (blue) neurons, defined within the 0-0.2 sec-long time window following the shock. **(G)** Average z-score (mean ± SEM) of excited (red) and inhibited (blue) neurons shown in E. **(H)** Chi-square tests comparing response type proportions between regions; gray shading and asterisks indicate significant differences. Fr2 vs PFC: χ² = 8.24, Cramér’s V = 0.05, p = 0.016; Fr2 vs BLA: χ² = 16.53, Cramér’s V = 0.07, p < 0.001; PFC vs BLA: χ² = 4.53, Cramér’s V = 0.08, p = 0.104. **(I)** Cumulative distributions of onset latency, response magnitude (change in firing rate, windows as in F), and response duration of the excited and inhibited neurons defined in F. Latency and duration were measured only in neurons with a response period starting within 200 ms after the shock (see Methods; n for Fr2, PFC, BLA: excited, 1057, 152, 79; inhibited, 634, 114, 90). Regions were compared pairwise with Kolmogorov-Smirnov tests (Bonferroni correction); asterisks indicate significant differences. Onset latency: Fr2 vs PFC, p = 0.008; Fr2 vs BLA, p = 0.001; PFC vs BLA, p < 0.001. All other comparisons were non-significant (p > 0.05).

#### Optotagging

Spike counts in the 0–0.1 s window after light onset were compared to the −0.1–0 s window using Wilcoxon signed-rank test. Neurons were classified as optotagged if p < 0.05 and z > 1.96 (z = (mean response − mean baseline) / SD of baseline).

#### Inverse optotagging

In recordings when interneurons were transduced by ArchT, spike counts in the 0–1 s window after light onset (before shock) were compared to the −1–0 s window. Neurons were classified as inverse optotagged if baseline FR was ≥ 0.5 Hz, FR during light was ≤ 0.5 Hz, the FR reduction was ≥ 75%, and p < 0.05 (Wilcoxon signed-rank test). Optotagged and inverse optotagged neurons were pooled in Figure 4A, D, and E. Baseline FR was calculated from the −1–0 s window before shock.

#### Light responses of non-tagged neurons

Light responses, i.e., when the spiking activity of distinct interneurons were either enhanced or suppressed, were quantified as the average z-score in the 0–0.25 s (optotagging recordings) or 0–0.5 s (ArchT recordings) window after light onset.

#### Optogenetic inhibition

All neurons in ArchT recordings except inverse optotagged neurons were included (Figure 5). Light and no-light trials were both z-scored to the no-light baseline. Statistical comparisons were performed on spike counts. FR in the pre-shock window (−0.5–0 s, during light) and the evoked response (FR 0–0.2 s minus FR −0.5–0 s) were compared between light and no-light trials. Shock responses were classified separately in no-light and light trials (Wilcoxon signed-rank test, 0–0.2 s vs −0.5–0 s); neurons with a significant response in either condition were classified as shock-excited or shock-inhibited (if the directions differed, the condition with the smaller p value decided; Figure 6). The evoked response of a shock-excited neuron was classified as increased or decreased during light if (1) the per-trial evoked FR differed between light and no-light trials (Mann-Whitney U test, p < 0.05), (2) the neuron had a significant shock response in at least one condition, (3) the post-shock FR changed in the same direction as the evoked response, and (4) the post-shock FR change was larger than the pre-shock FR change. The proportion of neurons with a changed evoked response (increased + decreased) was compared with the 5% expected by chance using a one-sided binomial test (Figure 6E).

#### Post-hoc analysis of silicon probe tracks

Following the final recording session, mice were anesthetized with isoflurane and decapitated, and the brains were removed. Brains were fixed in 4% paraformaldehyde for 24 h and cut into 150 µm coronal sections with a Leica VT1000S vibratome. Probe placement was confirmed based on the DiI signal, with sections aligned to the Allen Mouse Brain Reference Atlas (https://mouse.brain-map.org/static/atlas). Only on-target animals were included in the analysis.

### *In vitro* electrophysiology

#### Slice preparation

Acute 200 µm thick coronal slices containing Fr2 cortex were prepared from AAV-injected Vipr2-Cre and Ndnf-Cre mice (P70 – 186) using a VT1200S Vibratome (Leica, Germany). In these mice, AAV8-CAG-FLEX-eGFP or AAV1-hSyn-DIO-mCherry was injected into Fr2 four weeks before recordings. Animals were deeply anaesthetized with 4-5% isoflurane then decapitated and the brain was removed and placed into ice cold cutting solution containing (in mM): sucrose, 205.2; KCl, 2.5; NaHCO_3_, 26; CaCl_2_, 0.5; MgCl_2_, 5; NaH_2_PO_4_, 1.25; and glucose, 10, bubbled with 95% O_2_ and 5% CO_2_. The same solution was used to prepare acute slices that were placed in a submerged-type chamber in ACSF containing (in mM): NaCl, 126; KCl, 2.5; NaHCO_3_, 26; CaCl_2_, 2; MgCl_2_, 2; NaH_2_PO_4_, 1.25; glucose, 10 saturated with 95% O_2_ and 5% CO_2_ (pH = 7.2 – 7.4) at 36°C, which was then gradually cooled down to 22 – 24°C. Recordings were carried out in the same ACSF at 33 – 36 °C, slices were used up to 6 hours.

#### Electrophysiology and data analysis

Patch pipettes were pulled (Narishige PC-100 Vertical Puller, Amityville, NY) from thick-walled borosilicate glass capillaries with an inner filament (1.5 mm outer diameter, 0.86 mm inner diameter; Sutter Instruments, Novato, CA). Pipette resistance was 4 – 5 MΩ when filled with the intrapipette solution containing (in mM): K-gluconate, 130; KCl, 5; MgCl_2_, 2; EGTA, 0.05; creatine phosphate, 10; HEPES, 10; ATP, 2; GTP, 1; biocytin, 7 (pH = 7.3; 290–300 mOsm). Recordings were obtained using a Multiclamp 700B amplifier (Molecular Devices, CA) and signals were filtered at 10 kHz (Bessel filter) and digitized at 50 kHz with DigiData 1550B AD converter (Molecular Devices). Data were collected and analyzed using pClamp 10.4 or pClamp11.2 (Molecular Devices) and OriginPro 2018 and 2025 (OriginLab) software. Cells were visualized using infrared differential interference contrast (DIC) method using an Olympus BX61WI microscope (Olympus, Tokyo, Japan) with a 40x water immersion objective (NA = 0.8). Fluorescent protein expression in neurons was visualized with the aid of a mercury arc lamp and an sCMOS camera (Andor Technology).

#### Firing pattern analysis of interneurons

For firing pattern analysis, neurons were recorded in current-clamp mode at a holding potential of -65 mV. Voltage responses were tested with a series of hyperpolarizing and depolarizing square pulses of current with 800 ms duration and amplitudes between -270 and +270 pA 10 pA step intervals.

#### Post hoc cell type identification

After the recordings, slices were placed into a fixative solution containing 4% paraformaldehyde in 0.1 M phosphate buffer (pH, 7.4) to enable *post hoc* visualization of biocytin-filled neurons by applying fluorophore-conjugated streptavidin (Alexa488-SA; dilution 1:10,000; Sigma-Aldrich, St Louis, MO). Slices were mounted in Vectashield (Vector Laboratories) and confocal images were taken using a Nikon A1R microscope using a 10x objective and a 20x objective.

### Statistics

Proportions of response categories were compared with Chi-square test, and Cramér’s V was used as effect size. Distributions of latency, magnitude, and duration were compared using two-sample Kolmogorov-Smirnov test, with Bonferroni correction for the three pairwise region comparisons in Figure 1. In Figure 2, comparisons included VIP, ChC, and NPY interneurons; while PV and SST interneurons were excluded from these three response-parameter analyses. Additional comparisons were performed between VIP-CCK, VIP-Nkx2.1 and VIP interneurons sampled in reporter mice. Corrected P<0.05 was considered significant, with *P<0.05, **P<0.01, and ***P<0.001. The firing-rate panels were descriptive and were not subjected to inferential testing in these scripts. In Figure 4, light responses of non-tagged neurons were compared to 0 using Wilcoxon signed-rank test with Bonferroni correction for the five mouse lines. Differences between mouse lines were assessed with Kruskal-Wallis ANOVA. For optogenetics, light and no-light trials were compared using Wilcoxon signed-rank test; each mouse line was tested separately without correction, and only groups with n ≥ 5 were tested (Figure S6). Data are reported as mean ± SEM. Box plots show median and interquartile range; whiskers extend to 1.5× interquartile range. p < 0.05 was considered significant. Response duration, magnitude, and response-onset latency were compared using Kruskal–Wallis tests followed by pairwise two-sided Wilcoxon rank-sum tests. Pairwise P values were Bonferroni-corrected for the number of comparisons. For in vitro electrophysiological results, membrane voltage properties (maximal firing rate, action potential half width, input resistance) were compared using either a Two sample t-test or a Mann-Whitney U-test, statistical significance was defined as p<0.05.

**Figure 2.**
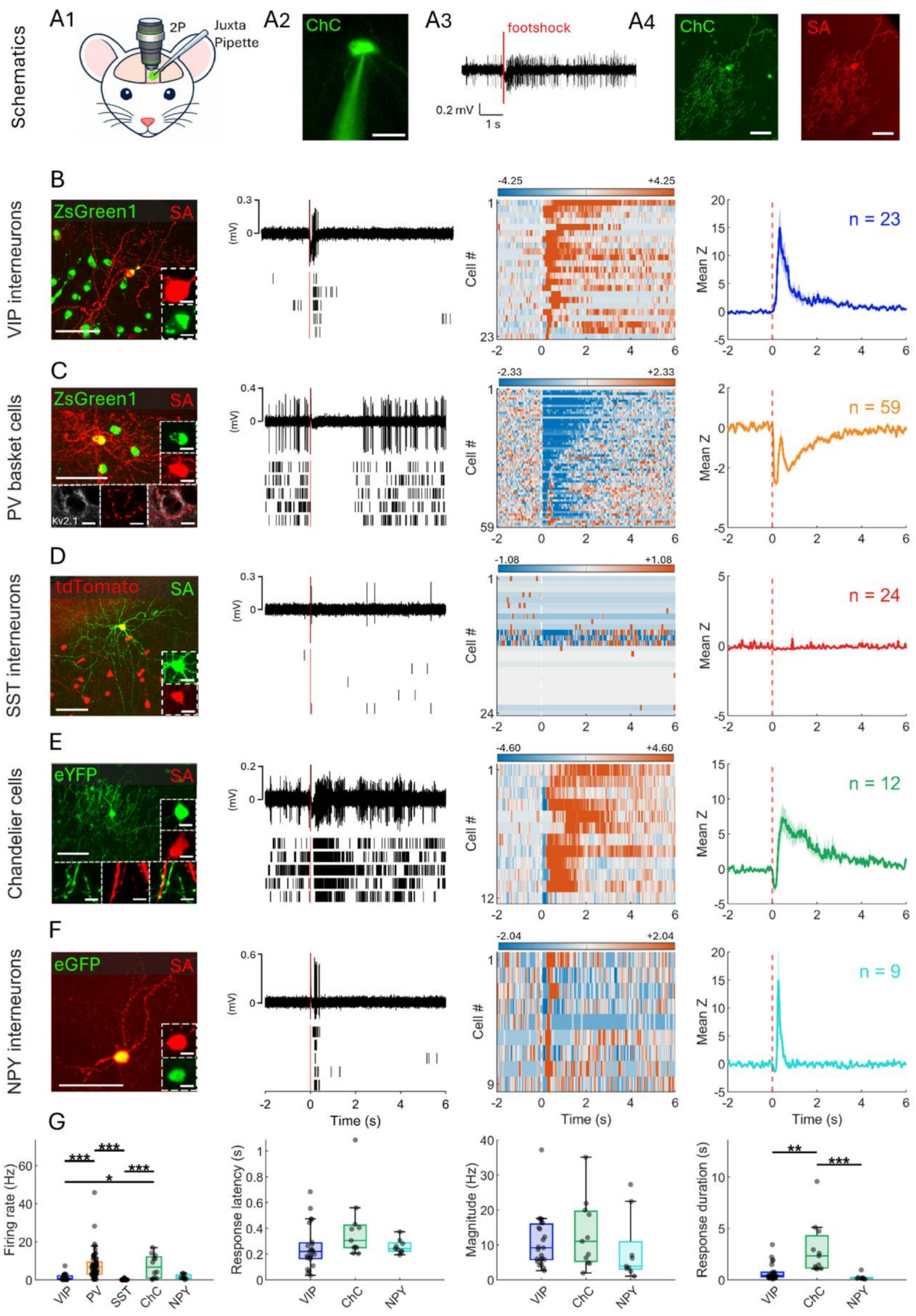
Cell-type-specific shock responses of Fr2 interneurons in anesthetized mice. **(A1)** Schematic showing two-photon-guided juxtacellular recording in anesthetized mice. **(A2)** A representative two-photon image of the recording pipette and targeted neuron transduced with AAV5-Ef1a-fDIO-EYFP in an Nkx2.1-Flpo mouse. Scale bar: 10 µm. **(A3)** A raw juxtacellular voltage trace recorded in the neurons shown in A2 and A4 aligned to shock delivery. **(A4)** Representative fluorescence images of the neurobiotin-filled chandelier cell (ChC) shown in A2. Left, EYFP expression; right, Streptavidin (SA) labeling. Scale bar: 50 µm. **(B-F)** Spike responses of VIP (B), PV (C), SST (D), ChC (E), and NPY interneurons (F). Scale bars: 10 µm and 50 µm. For each population, a representative image of a Streptavidin (SA)-labeled neuron is shown. The axonal varicosities of the example PV basket cell form close appositions with Kv2.1-immunoreactive soma membrane of a neuron (insets). The axon terminals of the example ChC contact the axon initial segment of a SA-labeled pyramidal cell (insets). Next to each image, an example raw juxtacellular voltage trace and five stimulus-aligned spike rasters, a heatmap of Z-scored peri-stimulus firing activity, and the population-average Z-score are shown. Time zero denotes shock onset. Cells in each heatmap are ordered by response class (inhibited, excited, and non-responsive) and then by response duration in descending order. Heatmap colors indicate negative (blue), near-zero (light gray), and positive (red) Z-scores. Population-specific color limits are set symmetrically at the 95th percentile of the absolute Z-score distribution. Population traces, mean ± SEM; N, the number of neurons. **(G)** Distributions of baseline firing rate for VIP, PV, SST, ChC, and NPY interneurons and shock-evoked response-onset latency, baseline-corrected shock-evoked response magnitude, and shock-evoked response duration for VIP, ChC, and NPY interneurons. Individual points represent cells; boxes show the median and interquartile range. Group differences were tested using Kruskal-Wallis ANOVA followed by Dunn-Sidak post hoc comparisons. Firing rate differed across groups (Kruskal-Wallis, p<0.001; Dunn-Sidak test: VIP vs PV, p<0.001; VIP vs SST, p=0.11; VIP vs ChC, p=0.018; VIP vs NPY, p=0.99; PV vs SST, p<0.001; PV vs ChC, p=1; PV vs NPY, p=0.08; SST vs ChC, p<0.001; SST vs NPY, p=0.11; and ChC vs NPY, p=0.42. Spike response duration differed across groups (Kruskal-Wallis p<0.001; Dunn-Sidak test: VIP vs ChC, p=0.003; VIP vs NPY, p=0.07, and ChC vs NPY, p<0.001. Response magnitude (Kruskal-Wallis P=0.24) and latency (P=0.06) did not show significant differences. *p<0.05, **p<0.01, and ***p<0.001.

## Results

### Aversive stimuli trigger both increases and decreases in neuronal activity across cortical structures

To characterize the spike responses associated with the aversive stimulus-evoked brain-state transition, we performed acute in vivo electrophysiological recordings in awake, head-fixed mice using multichannel silicon probes (Figure 1A-D). Because we aimed to determine the firing activity of identified interneurons driven by aversive stimuli, we focused primarily on the frontal cortex, a higher-order cortical region readily accessible for subsequent visually targeted recordings. Specifically, our experiments were performed in frontal area 2 (Fr2), also known as the medial agranular cortex (AGm) or secondary motor cortex (M2) (Figure 1B). Mild tail shocks were used as aversive stimuli because the timing of spiking evoked by this stimulus could be determined with high temporal reliability. Silicon-probe recordings in Fr2 revealed that shocks triggered abrupt and profound changes in neuronal activity. Of the 2,757 neurons recorded from 52 mice, 39% increased their spiking activity, 25% decreased their spiking activity, and the remaining neurons showed no change in ongoing firing during the initial signal-processing period, defined as the first 0.2 s after shock onset (Figure 1B–F). All subsequent analyses of in vivo electrophysiological recordings from awake mice were conducted within this time window.

To determine whether these bidirectional changes in neuronal activity and the presence of non-responsive neurons were specific to Fr2 or represented a more general phenomenon, we performed similar recordings in the medial prefrontal cortex (mPFC) and basolateral amygdala (BLA) (Figure 1E, G). As in Fr2, comparable proportions of neurons in these regions were excited or non-responsive following shock presentation; however, a larger proportion was inhibited in both the mPFC and BLA (Figure 1F). Thus, the proportions of excited, inhibited, and non-responsive neurons in Fr2 differed from those in the mPFC and BLA (chi-square test)(Figure 1H). In contrast, the mPFC and BLA contained similar proportions of neurons in the three response categories (Figure 1H).

To assess whether these cortical structures receive aversive signals through common or distinct pathways, we next compared spike response-onset latencies within the first 0.2 s after stimulus delivery. BLA neurons responded significantly earlier than neurons in the mPFC and Fr2, whereas Fr2 neurons responded earlier than mPFC neurons (Figure 1I). We also analyzed the magnitude and duration of the excitation and inhibition evoked by aversive stimulation and found no differences among the regions (Figure 1I). These results demonstrate that (i) aversive stimuli can increase, decrease, or leave neuronal spiking unchanged across cortical structures; (ii) the proportions of these response types can differ among regions; and (iii) response properties on a fine temporal scale can also vary among circuits, likely reflecting differences in local and long-range connectivity (Bedwell et al., 2014). Overall, our findings show that aversive stimulation elicits qualitatively similar categories of spike responses across these three cortical structures, suggesting a fundamental operating principle associated with the earliest stage of a brain-state transition in awake mice.

### Both disinhibitory and inhibitory interneurons are rapidly excited by aversive stimuli in Fr2

Previous studies have established that aversive stimuli excite VIP interneurons in various cortical structures (Krabbe et al., 2019; Ramos-Prats et al., 2022; Szadai et al., 2022). Moreover, it has been shown that VIP interneurons can suppress the firing of PV and SST interneurons, thereby disinhibiting excitatory principal neurons (Pfeffer et al., 2013; Pi et al., 2013; Krabbe et al., 2019). Reduced synaptic inhibition may therefore partially explain why a subset of cortical pyramidal cells increases its spiking activity following electrical shocks. However, this circuit mechanism could theoretically promote subcortical input-driven runaway excitation in recurrent excitatory networks unless counterbalanced by inhibition. We therefore sought to identify additional interneuron types that are excited by aversive stimuli and could provide inhibitory control during the initial stage of salient-signal processing. To this end, we performed visually guided juxtacellular recordings from different interneuron types in urethane-anesthetized mice while monitoring their spike responses to electrical shocks (Figure 2A) At the end of each experiment, the targeted cell was labeled with Neurobiotin by iontophoresis, allowing post hoc identification of the recorded neuron (Figure 2A).

Juxtacellularly recorded and subsequently morphologically identified interneurons in anesthetized mice were sampled in Fr2 (Figure S1). We first confirmed that VIP interneurons increased their firing in response to shocks. Consistent with the current circuit model (Letzkus et al., 2015), VIP interneurons recorded in Vip-Cre × Ai6 or Vip-Cre × Ai14 mice fired robustly following shock delivery (Figure 2B), although the magnitude and duration of their responses varied (Figure 2B, G).

We next monitored the activity of PV and SST interneurons in Pvalb-Cre × Ai6 and Sst-Cre × Ai14 mice, respectively. As expected, based on the current circuit model, spiking in morphologically identified PV basket cells was typically suppressed (Figure 2C; Figure S2). However, a subset of PV basket cells showed transient inhibition followed by excitation that was subsequently truncated by inhibition (n = 23), restricting their shock-evoked spiking to a brief interval (Figure 2C). We detected no major differences between these two groups of PV basket cells in dendritic morphology or baseline firing rate (Figure S2), suggesting that differences in their synaptic inputs may underlie the observed differences in shock-evoked spiking. SST interneurons, however, were typically non-responsive under our recording conditions (Figure 2D). These findings corroborate previous reports that VIP interneurons can disinhibit cortical pyramidal cells by suppressing the activity of PV and SST interneurons during aversive stimulation (Pi et al., 2013; Letzkus et al., 2015; Krabbe et al., 2019).

We then assessed shock-evoked responses in two additional interneuron types: chandelier cells (ChCs) and layer 1 interneurons. ChCs were sampled in offspring of Nkx2.1-CreERT2 × LSL-Flpo mice. Flpo expression was induced by tamoxifen injection at P0, followed by AAV5-EF1a-fDIO-eYFP injection at P35–40 (Taniguchi et al., 2013; Wang et al., 2019). Layer 1 interneurons were recorded either in Npy-Cre × Ai6 mice or in offspring generated by crossing Npy-Cre mice with Cck-GfpcoIN mice, resulting in GFP expression in interneurons that co-express NPY and cholecystokinin (CCK). Thus, we recorded spiking in interneurons expressing NPY or both NPY and CCK, markers characteristic of neurogliaform cells in layer 1. We found that both ChCs and layer 1 NPY interneurons were excited by shocks (Figure 2E, F). Comparisons among VIP interneurons, ChCs, and layer 1 NPY interneurons revealed no differences in spike response onset latency or magnitude (Figure 2G). In contrast, response duration was significantly longer in ChCs (Figure 2G). Because both ChCs and layer 1 NPY interneurons exert powerful inhibitory control over pyramidal neurons (Tamas et al., 2003; Veres et al., 2014), they may contribute substantially to limiting shock-driven excitation.

### Distinct shock-evoked responses among Fr2 VIP interneurons

VIP interneurons are known to be genetically heterogeneous and to express distinct sets of neuropeptides and proteins (Tasic et al., 2018; Jiang et al., 2023). To determine whether this genetic heterogeneity corresponds to distinct shock-evoked spike responses, we performed experiments using various mouse lines to visualize different populations of VIP interneurons. First, we examined spike responses in VIP-CCK interneurons by recording GFP-expressing interneurons in Vip-Cre × Cck-GfpcoIN mice (Figure S3; (Vereczki et al., 2021)). We found that VIP-CCK interneurons were uniformly excited by shocks (Figure 3A). We next recorded spiking in a distinct population of VIP interneurons expressing choline acetyltransferase (VIP-ChAT interneurons) (Figure S3; (Dudai et al., 2020; Granger et al., 2020)), revealing that VIP-ChAT interneurons did not respond to shocks (Figure 3B). Finally, we examined spiking in VIP-Nkx2.1 interneurons. We observed that tamoxifen injection at P2 into the offspring of Nkx2.1-CreERT2 × LSL-Flpo mice, followed by AAV5-EF1a-fDIO-eYFP injection, labeled a large number of interneurons with dendritic arbors characteristic of VIP interneurons. Indeed, VIP immunostaining confirmed that most of these Nkx2.1-Flpo interneurons expressed VIP (Figure S3), thereby defining the VIP-Nkx2.1 interneuron group. When we examined the responses of VIP-Nkx2.1 interneurons to shock delivery, we found that they increased their spiking, but with a considerable delay (Figure 3C). The onset latency, magnitude and response duration of shock-evoked spiking differed significantly in VIP-Nkx2.1 interneurons in comparison to VIP-CCK and VIP interneurons sampled in reporter mice (Figure 3D). Collectively, these results demonstrate that VIP interneurons are functionally heterogeneous and suggest that this heterogeneity may be related to their neurochemical identity.

**Figure 3.**
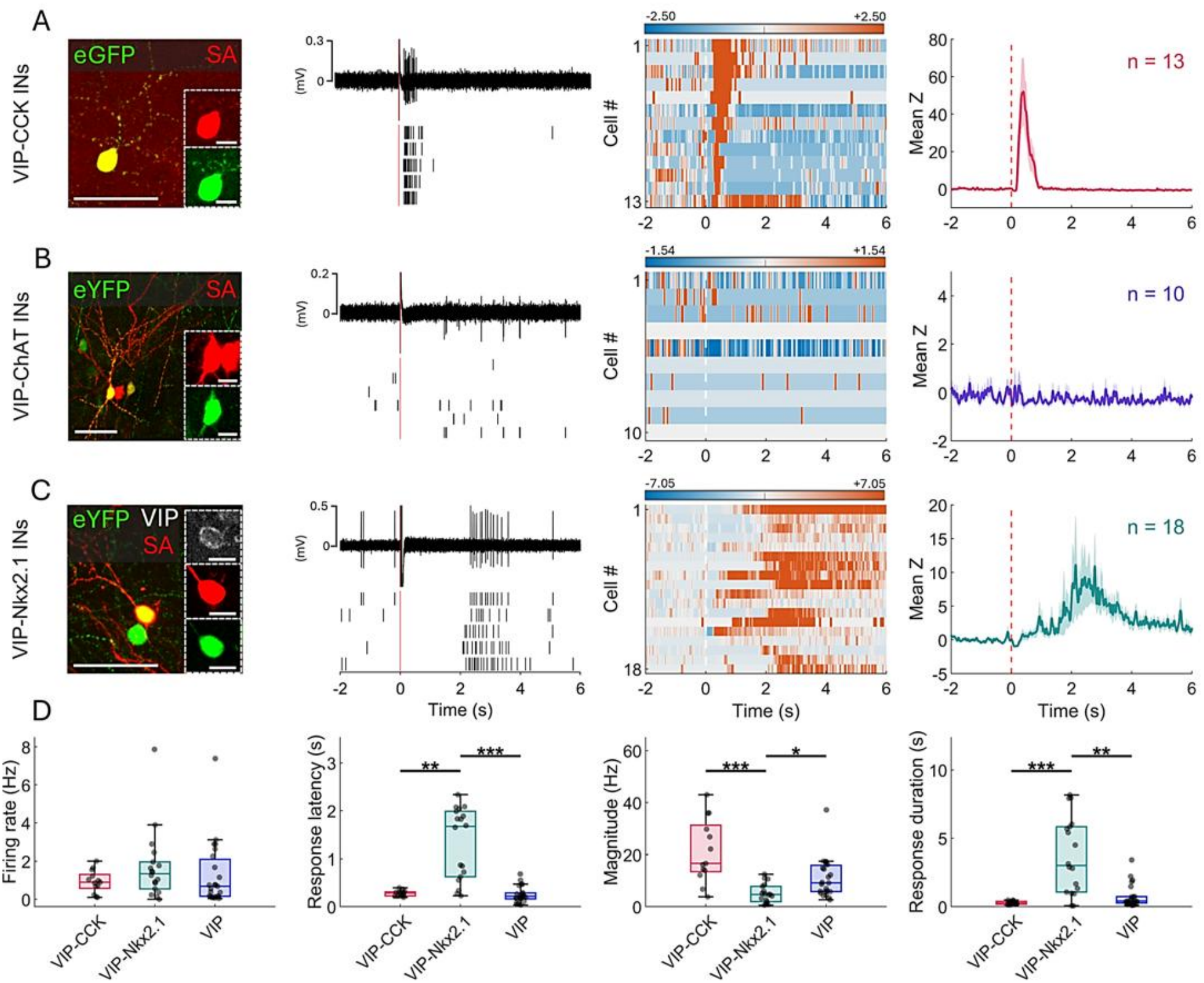
Shock-evoked spike responses of distinct Fr2 VIP interneuron groups in anesthetized mice. **(A)** Spike responses in VIP-CCK interneurons. **(B)** Spike responses in VIP-ChAT interneurons. **(C)** Spike responses in VIP-Nkx2.1 interneurons. For each group, a representative image of a Streptavidin (SA)-labeled neuron (Scale bars: 10 µm and 50 µm) is followed by an example raw juxtacellular voltage trace and five stimulus-aligned spike raster, a heatmap of Z-scored peri-stimulus firing activity, and the population-average Z-score. Time zero denotes shock onset. Cells in each heatmap are ordered by response class and then by response duration in descending order. Heatmap colors indicate negative (blue), near-zero (light gray), and positive (red) Z-scores. Population-specific color limits are set symmetrically at the 95th percentile of the absolute Z-score distribution. Population traces, mean ± SEM; N, the number of cells. **(D)** Distributions of baseline firing rate, shock-evoked response-onset latency, baseline-corrected shock-evoked response magnitude, and shock-evoked response duration for VIP-CCK, VIP-Nkx2.1 interneurons and VIP interneurons from Figure. 2 recorded in Vip-Cre x Ai6 and Vip-Cre x Ai14 mice. Latency and magnitude included excited cells only. Individual points represent cells, and boxes show the median and interquartile range. For each measure, groups were first compared using a Kruskal-Wallis test; following a significant omnibus result, pairwise comparisons used Dunn-Sidak adjustment. Firing rate was not significant (Kruskal-Wallis P=0.34). Latency differed across groups (Kruskal-Wallis P=7.48×10⁻⁷); adjusted pairwise P values were 0.002 for VIP-CCK versus VIP-Nkx2.1, 0.55 for VIP-CCK versus VIP, and 5.26×10⁻⁷ for VIP-Nkx2.1 versus VIP. Magnitude differed across groups (Kruskal-Wallis P=3.21×10⁻⁵); adjusted P values were 2.25×10⁻⁵, 0.10, and 0.012 for those same comparisons, respectively. Response duration differed across groups (Kruskal-Wallis P=6.73×10⁻⁵); adjusted P values were 9.09×10⁻⁵, 0.37, and 0.004, respectively. *P<0.05, **P<0.01, and ***P<0.001; plotted significance is based on Dunn-Sidak-adjusted P values.

### Diverse shock-evoked responses among Fr2 interneurons in awake mice

Our juxtacellular recordings revealed that at least two interneuron types, in addition to VIP interneurons, were excited by mild electrical shocks with similarly short latencies. Because anesthesia altered the properties of shock-evoked responses (Figure S4), we sought to determine the firing activity of distinct interneuron types in awake mice by combining silicon-probe recordings with optotagging in head-fixed animals (Figure 4; Figure S5). We injected a Cre-dependent construct encoding the excitatory opsin ChRmine into Fr2 of different transgenic mouse lines and identified transduced interneurons using repeated light pulses (Figure S6).

**Figure 4.**
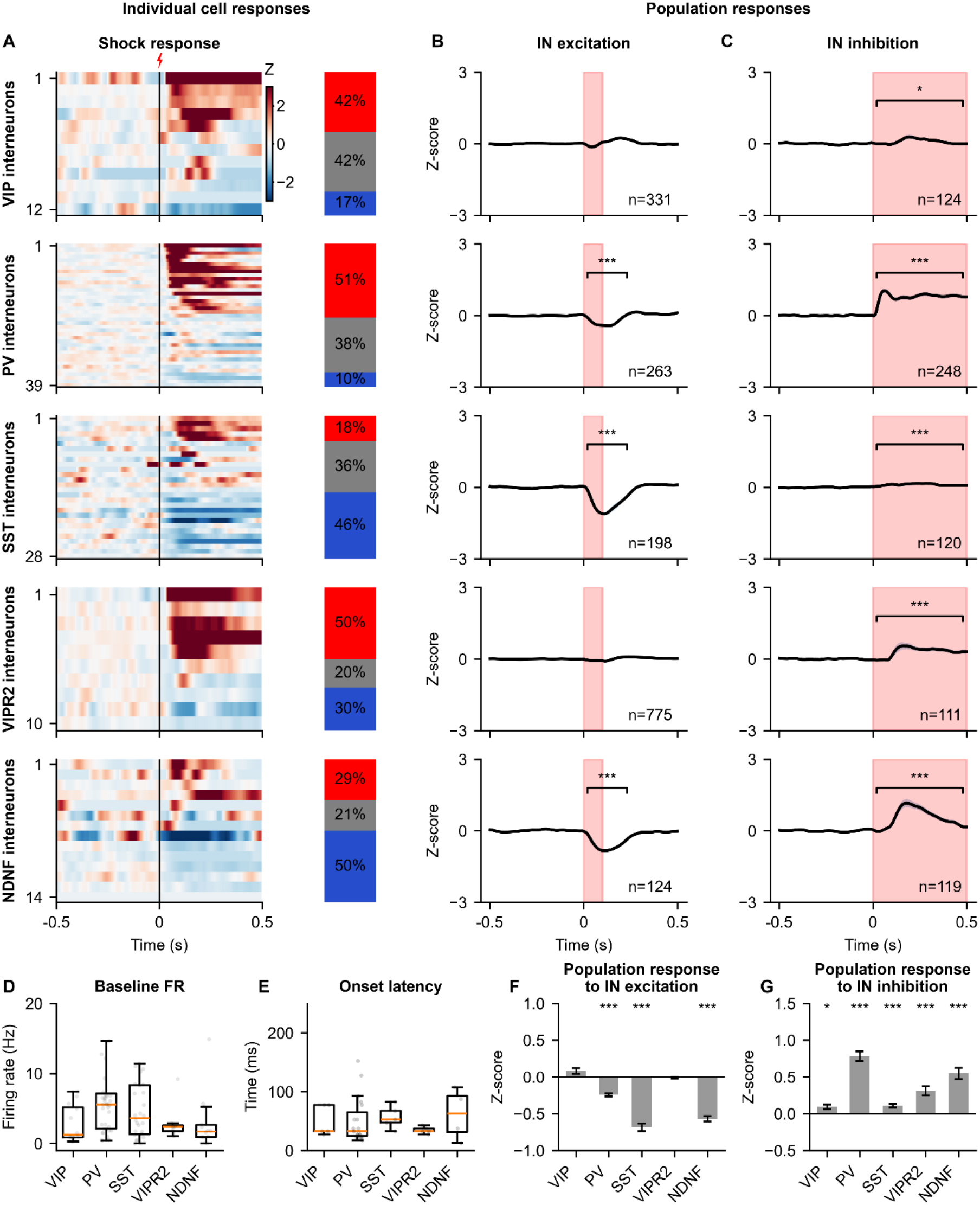
Shock-evoked spike responses of optotagged Fr2 interneurons in awake mice and their effects on population activity. **(A)** Left: Z-scored heatmaps of shock responses of optotagged and inverse optotagged VIP, PV, SST, VIPR2, and NDNF neurons (NDNF includes wide-spiking inverse optotagged neurons from NDNF-Cre × VIPR2-Cre mice; see Methods), sorted by response type and onset latency. Red sign indicates shock onset. Right: proportions of excited (red), non-responsive (gray), and inhibited (blue) neurons (Wilcoxon signed-rank test, 0–0.2 s vs −0.5–0 s). **(B)** Average z-score (mean ± SEM) of non-tagged neurons in optotagging recordings, aligned to light onset. Red shading indicates light delivery (100 ms). n is indicated in each panel. Brackets and asterisks indicate the window tested in F. **(C)** Same as B for non-tagged neurons in ArchT recordings; brackets and asterisks indicate the window tested in G. **(D)** Baseline firing rate (−1–0 s before shock) of tagged neurons. Kruskal-Wallis test, p = 0.018. **(E)** Onset latency of excited tagged neurons (response period starting within 200 ms, as in Figure 1I). Kruskal-Wallis test, p = 0.655. **(F)** Average z-score (0–0.25 s, mean ± SEM) of non-tagged neurons shown in B. One-sample t-test vs 0 with Bonferroni correction: VIP, p = 0.250; VIPR2, p = 1.000; PV, SST, and NDNF, p < 0.001. **(G)** Average z-score (0–0.5 s, mean ± SEM) of non-tagged neurons shown in C. One-sample t-test vs 0 with Bonferroni correction: VIP, p = 0.019; PV, SST, VIPR2, and NDNF, p < 0.001. In D and E, individual neurons are shown as gray circles.

We first examined shock-evoked responses in VIP interneurons recorded in Vip-Cre mice. A subset of optotagged VIP interneurons showed increased firing in response to shocks (Figure 4A), consistent with our juxtacellular recordings (Figure 2B). However, we also observed VIP interneurons that were non-responsive or inhibited following shock delivery. Thus, VIP interneurons did not respond homogeneously to this aversive stimulus, consistent with the functional heterogeneity observed in our juxtacellular recordings (Figure 3). Similarly diverse shock-evoked responses were observed among optotagged PV and SST interneurons identified in Pvalb-Cre and Sst-Cre mice, respectively (Figure 4A).

To investigate ChC spiking under awake conditions, we used Vipr2-Cre mice because recent studies have suggested that this mouse line preferentially targets these GABAergic interneurons (Tasic et al., 2018; Jung et al., 2023). Accordingly, we found that Cre-dependent expression of reporter proteins in Fr2 labeled interneurons that formed axonal cartridges composed of arrays of boutons characteristic of ChCs (Figure S7A, B). Immunostaining showed that 70% of virus-transduced neurons were immunoreactive for PV, a reliable marker of fast-spiking interneurons, including ChCs (Figure S7C; (Cauli et al., 1997; Kawaguchi and Kubota, 1997)). Indeed, all fast-spiking interneurons examined in Vipr2-Cre mice were morphologically identified as ChCs in Fr2 (n = 19). However, we also identified some AAV-transduced neurons that were not ChCs (Figure S7E). These neurons were located primarily in layers 1/2 and had active and passive membrane properties distinct from those of ChCs (non-ChCs, n = 9; ChCs, n = 19; Figure S7F–H). Based on these anatomical and in vitro electrophysiological findings, we concluded that the majority of virally transduced neurons in Fr2 of Vipr2-Cre mice were ChCs, allowing us to characterize shock-evoked responses in this cell type. In awake mice, most optotagged ChCs were excited by shocks (Figure 4A), consistent with the juxtacellular recordings, although we also observed non-responsive and inhibited ChCs following shock delivery (Figure 4A).

Finally, we examined the responses of layer 1 interneurons to electrical shocks. We used Ndnf-Cre mice to target GABAergic interneurons in layer 1 (Abs et al., 2018; Schuman et al., 2019). Our in vitro electrophysiological recordings in Fr2 supported previous observations regarding this mouse line (Figure S7I): NDNF interneurons in layer 1 displayed a late-spiking phenotype (n = 6; Figure S7J, K), characteristic of cortical neurogliaform cells. In this mouse line, shocks increased spiking in a subset of NDNF interneurons (n = 4; Figure 4A), whereas the remaining ten optotagged neurons were inhibited or non-responsive (Figure 4A). Collectively, the results obtained in awake mice corroborate our juxtacellular recordings by showing that subsets of VIP interneurons, ChCs, and layer 1 interneurons are excited by mild electrical shocks. We also observed shock-excited PV and SST interneurons (Figure 4A), which were not detected under anesthesia (Figure 2). Importantly, spike response-onset latencies did not differ among shock-excited interneuron types in awake mice (Figure 4E), indicating that all interneuron types were recruited with similar timing. Our results further demonstrate that shock-evoked responses within each interneuron category are diverse and include excitation, inhibition, and no response, although the proportions of these response types may differ among cell types. Overall, these findings indicate that aversive stimuli simultaneously recruit both disinhibitory and inhibitory interneurons in Fr2.

### Effect of distinct interneuron types on spontaneous neuronal activity in Fr2

In these experiments, optotagging with light pulses was used to identify interneuron types. This approach also allowed us to assess how excitation of each interneuron type affected the baseline activity of simultaneously recorded neighboring neurons. For optotagging, 100-ms light pulses were used to excite ChRmine-expressing interneurons (in the absence of shocks). We found that activation of VIP interneurons and VIPR2 ChCs produced a modest decrease followed by a small increase in population spiking, resulting in no significant change in overall population activity within the 0-0.25 sec-long analysis window (Figure 4B, F). In contrast, activation of PV, SST, or NDNF interneurons robustly suppressed population spiking during the same period (Figure 4B, F).

We next tested how inhibition of these five interneuron types affected baseline population activity by expressing the inhibitory opsin archaerhodopsin-3 (ArchT) in each population. During 500-ms light pulses delivered in the absence of shocks, overall neuronal activity increased either transiently or more persistently when these interneuron populations were inhibited (Figure 4C, G). Interestingly, inhibition of VIP and SST interneurons had only modest but significant effects on baseline firing, indicating that these interneurons may be less active under baseline conditions (Figure 4C, G).

In summary, these population-level data indicate that (i) activation of NDNF interneurons exerts an effect on average population spiking comparable to those of PV and SST interneurons; (ii) activation of VIP interneurons and VIPR2 ChCs has no significant net effect on baseline activity during the period when other interneurons inhibit their targets; (iii) VIP and SST interneurons contribute relatively little to the overall inhibition of population spiking under baseline conditions because suppressing their activity produces only minor effects; and (iv) PV, VIPR2 and NDNF interneurons provide tonic inhibitory control over population activity, as inhibiting them significantly increases the baseline firing rate.

### Interneuron control at the initial stage of shock-evoked spike responses in Fr2

Our results indicated that, in awake mice, each interneuron type examined contained cells activated by shocks, although the prevalence of these excited neurons differed among cell types (Figure 4A). We therefore sought to determine which interneuron types contributed most strongly to the control of shock-evoked excitation in Fr2 at the population level. ArchT was expressed in genetically defined interneuron populations, and mild electrical shocks were delivered to awake, head-fixed mice in alternating trials with or without light illumination. We confirmed that light activation of ArchT in transduced Fr2 interneurons significantly suppressed their shock-evoked spiking (Figure S6). We then compared aversive stimulus-evoked spike responses between light-on and light-off trials in individual Fr2 neurons (Figure 5).

**Figure 5.**
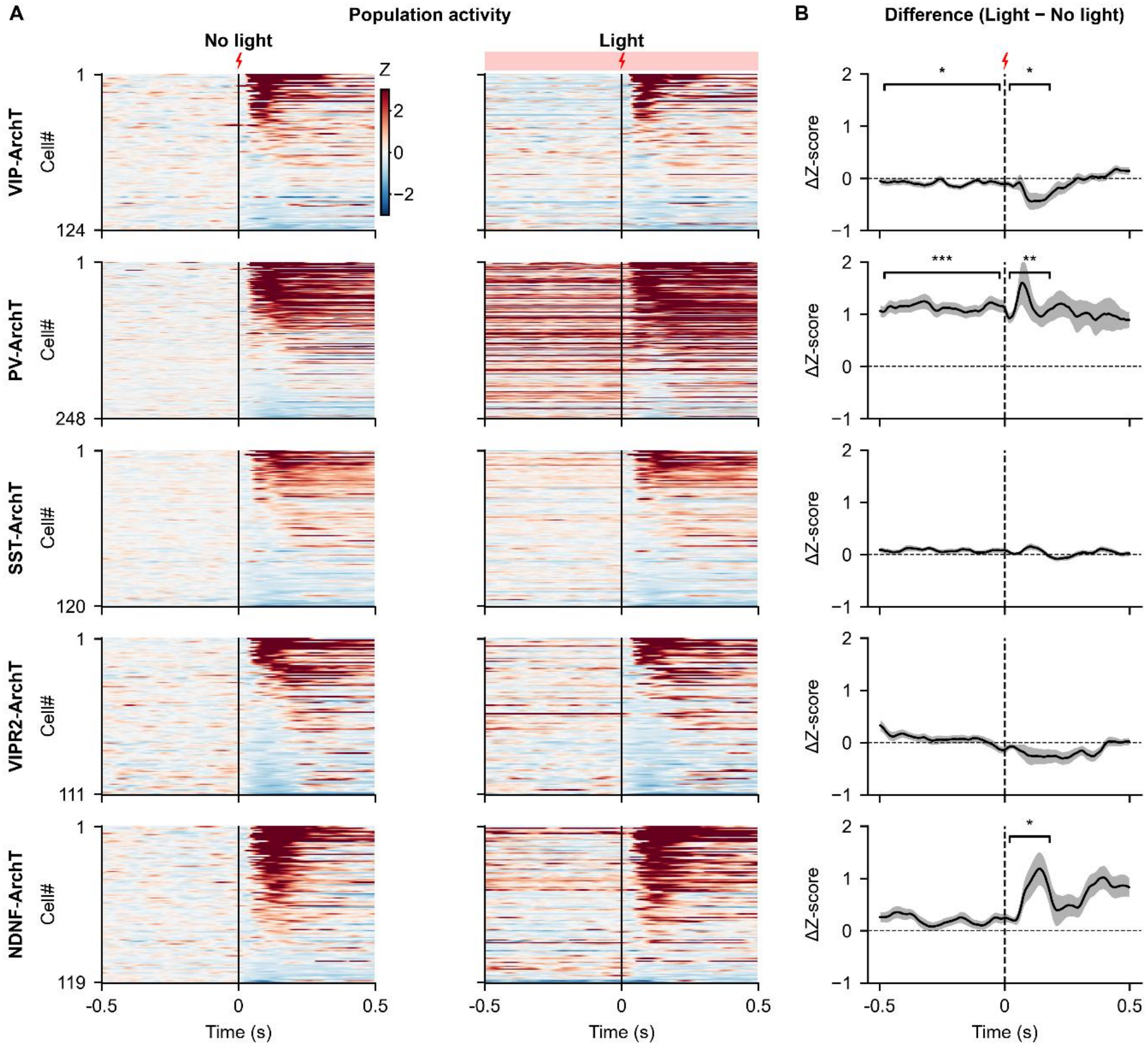
Effect of interneuron inhibition on shock-evoked spike responses in Fr2. **(A)** Z-scored heatmaps of shock responses of Fr2 neurons in VIP-ArchT, PV-ArchT, SST-ArchT, VIPR2-ArchT, and NDNF-ArchT mice in no light (left) and light (right) trials, both z-scored to the no-light baseline and sorted by the no-light response. Inverse optotagged neurons were excluded. Red signs indicate shock onset. **(B)** Difference of z-scores between light and no light trials (mean ± SEM). Firing rate (FR) was compared between light and no light trials (Wilcoxon signed-rank test) before the shock (−0.5–0 s) and for the evoked response (FR 0–0.2 s minus FR −0.5–0 s); brackets and asterisks indicate significant differences. Pre-shock: VIP, p = 0.013; PV, p < 0.001; SST, p = 0.179; VIPR2, p = 0.245; NDNF, p = 0.145. Evoked response: VIP, p = 0.045; PV, p = 0.009; SST, p = 0.246; VIPR2, p = 0.130; NDNF, p = 0.011.

Comparison of shock-evoked population activity between light-on and light-off trials within the first 0.2 sec-long window showed that inhibiting VIP interneurons reduced both baseline firing and overall spiking following shocks, consistent with their disinhibitory function (Figure 5A, B). Inhibiting PV interneurons also significantly altered shock-evoked responses, although baseline population activity increased significantly, consistent with the high baseline firing rate of PV interneurons (Figure 5A, B). In contrast, inhibition of either SST or VIPR2 ChCs did not significantly alter shock-evoked population activity (Figure 5A, B). Inhibition of NDNF interneurons, however, significantly increased shock-evoked spiking, indicating that these layer 1 interneurons exert powerful inhibitory control over population activity evoked by aversive stimuli (Figure 5A, B). Thus, our results revealed that three of the five interneuron types examined control shock-evoked spiking in Fr2.

### Shock-excited neurons are under the control of distinct interneurons in Fr2

In principle, these changes in shock-evoked spike responses could reflect altered spiking among shock-excited neurons, shock-inhibited neurons, or both populations. To determine which population was most affected, we analyzed light-induced changes in shock-evoked activity in the first 0.2 sec-long period separately in shock-excited and shock-inhibited neurons. This analysis was restricted to the three interneuron types whose inhibition significantly altered spiking upon shock delivery (Figure 5). We found that shock-excited neurons showed significant, but opposite, changes during this early stage when VIP and NDNF interneurons were inhibited (Figure 6A-E). Inhibiting VIP interneurons resulted in a drop in spiking of shock-excited neurons (Figure 6A-C) because more shock-excited neurons were inhibited than excited (Figure 6B-E). In contrast, spiking in shock-excited neurons was significantly increased both at population (Figure 6A-C) and single cell levels (Figure 6A, D, E) when NDNF interneurons were inhibited. These results show that shock-evoked spiking in shock-excited neurons are simultaneously controlled by dis-inhibitory and inhibitory interneurons. No change was found in spiking of shock-inhibited neurons in either case (Figure 6F). Further, we observed that the baseline spiking of shock-excited but not shock-inhibited neurons decreased, when VIP interneurons were inhibited (Figure 6A, B).

**Figure 6.**
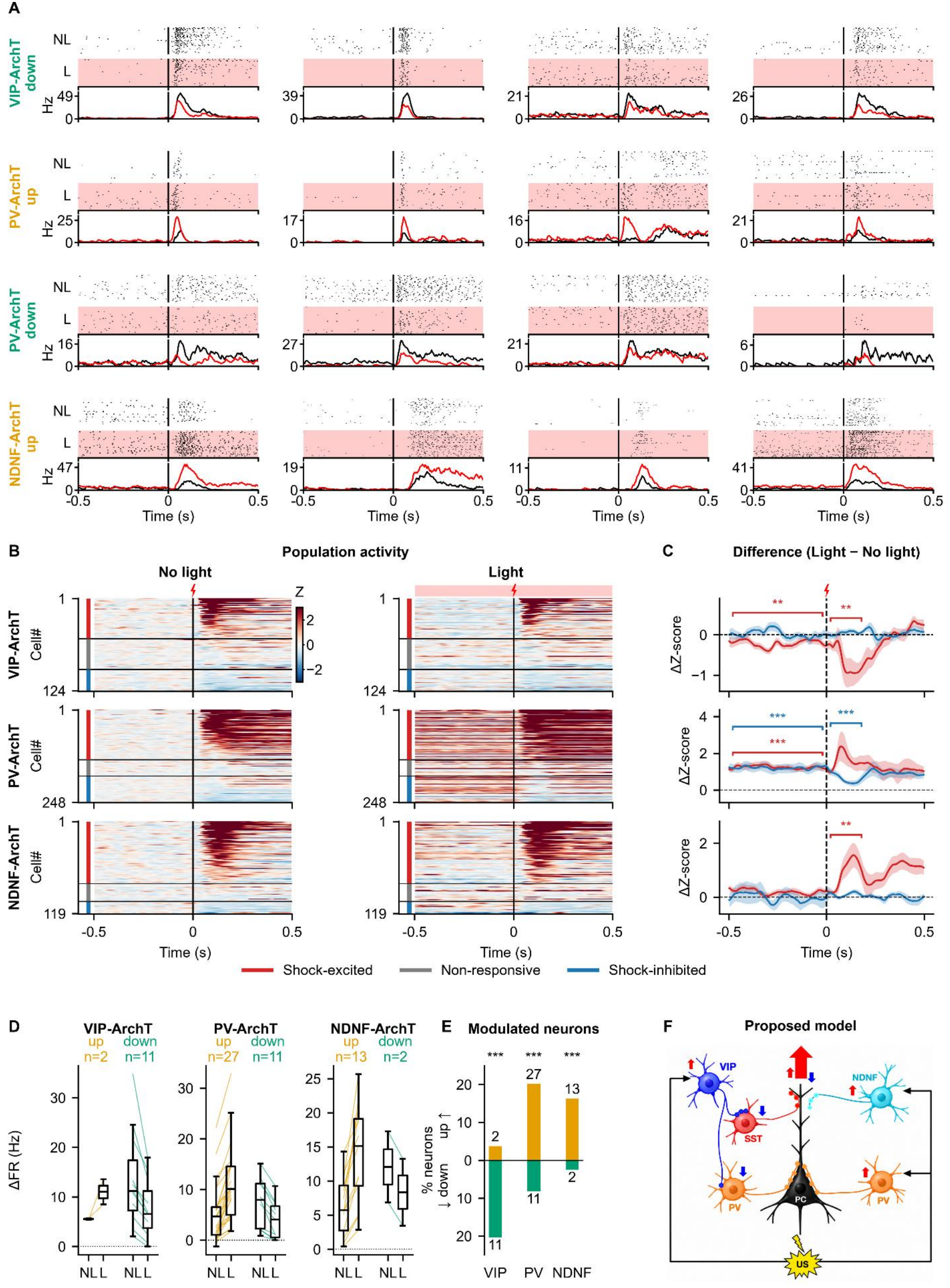
Interneuron inhibition primarily affects shock-excited neurons in Fr2. **(A)** Representative shock-excited neurons with decreased (VIP, PV) or increased (PV, NDNF) evoked response during light. Spike rasters of no light (NL, top) and light (L, bottom, red shading) trials, and firing rate (5 ms bins, 20 ms causal half-Gaussian smoothing; black, no light; red, light). No light and light trials were interleaved and are shown in separate blocks for display. Mann-Whitney U test on per-trial evoked firing rate, light vs no light: p < 0.05 for all examples. **(B)** Z-scored heatmaps as in Figure 5A for VIP-ArchT, PV-ArchT, and NDNF-ArchT mice, grouped into shock-excited (red bar), non-responsive (gray bar), and shock-inhibited (blue bar) neurons (see Methods) and sorted by the no-light response within each group. n (excited, non-responsive, inhibited): VIP, 54, 41, 29; PV, 134, 43, 71; NDNF, 80, 23, 16. Red signs indicate shock onset. **(C)** Difference of z-scores between light and no light trials (mean ± SEM) of shock-excited (red) and shock-inhibited (blue) neurons. Pre-shock and evoked firing rate compared as in Figure 5B (Wilcoxon signed-rank test); colored brackets and asterisks indicate significant differences. Shock-excited, pre-shock: VIP, p = 0.001; PV, p < 0.001; NDNF, p = 0.238; evoked response: VIP, p = 0.007; PV, p = 0.983; NDNF, p = 0.004. Shock-inhibited, pre-shock: VIP, p = 0.686; PV, p < 0.001; NDNF, p = 0.632; evoked response: VIP, p = 0.162; PV, p < 0.001; NDNF, p = 0.562. **(D)** Evoked response of shock-excited neurons whose evoked response increased (up, orange) or decreased (down, green) during light, in no light (NL) and light (L) trials; lines connect individual neurons. Shock-excited neurons and changed evoked responses were classified per neuron (see Methods). Example neurons are shown in S10 Figure. **(E)** Percentage of shock-excited neurons with increased (up) or decreased (down) evoked response; numbers indicate neuron counts. Shock-excited neurons: VIP, n = 54; PV, n = 134; NDNF, n = 80. One-sided binomial test of the proportion of changed neurons (up + down) against 5%: VIP, PV, and NDNF, p < 0.001. (**F**) Schematic circuit diagram of parallel disinhibitory (left) and inhibitory (right) circuits that regulate spiking in shock-excited neurons in Fr2.

Analysis of these experiments when PV interneurons were inhibited revealed a more complex effect. First, we observed a significant increase in baseline firing of both shock-excited and shock-inhibited neurons (Figure 6A-C). Second, shock-excited neurons showed an overall tendency toward increased spiking (Figure 6B-C), although this effect did not reach statistical significance because changes in spiking of individual neurons were heterogeneous: approximately two-thirds of shock-excited neurons further increased their spiking, whereas approximately one-third decreased their spiking (Figure 6D, E). Third, although the magnitude of the inhibition was larger in shock-inhibited neurons when PV interneurons were inhibited by light (Figure 6C), it is likely due to the increased baseline spike rates. These shock-inhibited neurons still fired more spikes upon shock delivery when PV interneurons were silenced (Figure 7). Thus, these results collectively show that all three interneuron types predominantly regulate the spiking of shock-excited neurons in Fr2, while PV interneurons also modulate shock-inhibited neurons.

**Figure 7.**
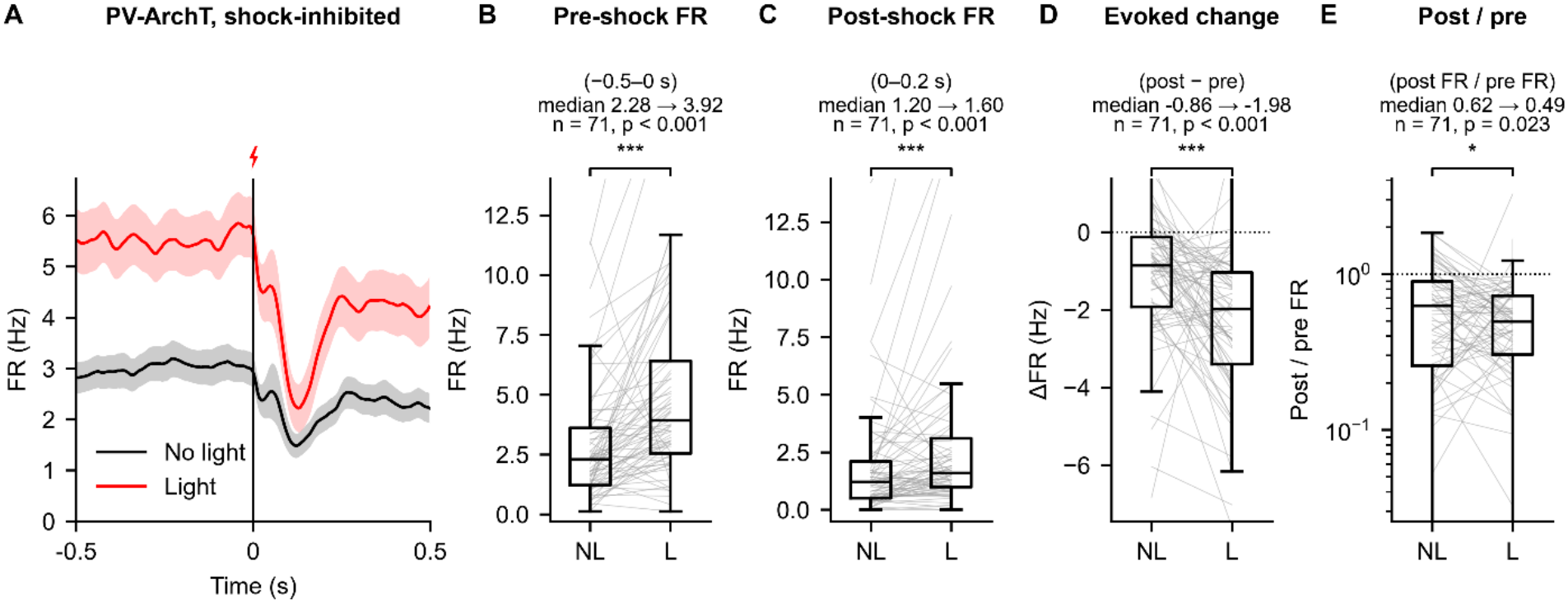
PV interneurons contribute to shock-evoked inhibition in Fr2. **(A)** Average firing rate (FR; mean ± SEM) of shock-inhibited neurons in PV-ArchT mice (see Fig 6A) in no light (black) and light (red) trials, aligned to shock onset (red sign). **(B–E)** Pre-shock FR **(B)**, post-shock FR **(C)**, evoked change (post − pre; **D**), and post/pre FR ratio **(E**; log scale) in no light (NL) and light (L) trials; lines connect individual neurons. Wilcoxon signed-rank test.

In summary, our results show that VIP, PV, and layer 1 NDNF interneurons control shock-evoked population activity (Figure 6F). Whereas VIP interneurons promote firing of shock-excited neurons through disinhibition, layer 1 NDNF interneurons simultaneously inhibit spiking in shock-excited neurons. In contrast, PV interneurons bidirectionally regulate spiking in shock-excited neurons: they predominantly suppress spiking in shock-excited neurons but, to a lesser extent, may promote shock-triggered spiking by inhibiting other interneurons, such as SST interneurons (Wolff et al., 2014; Walker et al., 2016; Preuss et al., 2026). Thus, disinhibition and inhibition act simultaneously to control aversive stimulus-evoked spiking at the initial stage of information processing in Fr2.

## Discussion

Detection and processing of aversive signals are critical first steps in an organism’s adaptive response. This process begins with an abrupt change in neuronal activity that shifts the network into a different operational mode. In this study, we found that, during the initial signal-processing period, (1) mild electrical shocks evoked qualitatively comparable spiking responses in the Fr2 frontal cortex, mPFC, and BLA, including increases, decreases, and no change in neuronal activity; (2) in addition to disinhibitory VIP interneurons, aversive stimuli excited subsets of all other interneuron types examined, although to different extents; (3) inhibiting VIP interneurons during shock delivery decreased spiking, inhibiting layer 1 NDNF interneurons significantly increased it, and inhibiting PV interneurons produced both increases and decreases in spiking; and (4) these changes were observed predominantly among shock-excited neurons. These findings suggest that an aversive stimulus triggers a stereotyped pattern of population activity across these cortical structures and may induce a brain-state transition controlled in parallel by at least three interneuron circuits. Thus, mild electrical shocks recruit a complex and coordinated response among inhibitory cell types. Because disinhibitory VIP interneurons, together with layer 1 NDNF and PV interneurons, regulate firing among shock-excited neurons, these results imply a “tug-of-war” mechanism through which disinhibition and inhibition cooperatively adjust spiking levels.

Previous studies have reported qualitatively similar responses to aversive and appetitive stimuli in cortical and subcortical areas (Park and Moghaddam, 2017; Corder et al., 2019; Del Arco et al., 2020; Ramos-Prats et al., 2022; Acuna et al., 2023), consistent with our findings across three cortical structures. Although the overall population responses were similar, spike timing differed among the three regions. First, shocks evoked spiking earlier in the BLA than in the two cortical regions. This finding is consistent with human data showing that noxious stimuli activate the amygdala significantly earlier than prefrontal and frontal cortical regions (Bastuji et al., 2016). Second, the latency of excitatory responses also differed between Fr2 and the mPFC, indicating that these neighboring cortical regions process incoming aversive signals differently, likely because of differences in their local and long-range connectivity (Bedwell et al., 2014). In contrast, the properties of inhibitory responses did not differ among the three regions. As VIP interneurons are simultaneously excited by aversive stimuli in numerous cortical areas (Szadai et al., 2022), and comparable interneuron types are present across cortical networks (Kim et al., 2017; Tasic et al., 2018; Yao et al., 2021) and can be similarly excited by subcortical afferents conveying information from the periphery (Wall et al., 2016; Krabbe et al., 2019), our results suggest that the aversive stimulus-triggered brain-state transition may involve common circuit mechanisms that recruit the same interneuron types across regions during the early phase of salient-signal processing.

The prevailing circuit model of cortical responses to aversive stimulation is based on the observation that salient stimuli robustly excite disinhibitory VIP interneurons, which, in turn, suppress the spiking of PV and SST interneurons (Letzkus et al., 2015; Kullander and Topolnik, 2021). Our results confirmed that VIP interneurons are typically activated by shocks, whereas SST interneurons tend to be inhibited in Fr2. Consistent with the disinhibitory function of VIP interneurons, inhibiting them during shock delivery reduced shock-evoked neuronal activity. Moreover, inhibiting SST interneurons during shock delivery did not alter shock-evoked spiking, whereas their targeted optogenetic activation robustly suppressed population activity. Together, these findings are consistent with the inhibition of SST interneurons by VIP cells during shock delivery. In contrast, inhibiting PV interneurons during shocks increased activity in more shock-excited and shock-inhibited neurons than it decreased. This finding is consistent with the net recruitment of PV-mediated inhibition rather than a population-wide suppression of PV interneuron firing by shocks in Fr2. This interpretation is also consistent with previous studies reporting weak inhibitory input from VIP interneurons onto PV interneurons (Pfeffer et al., 2013; Pi et al., 2013).

In line with previous reports (Bienvenu et al., 2012; Massi et al., 2012; Abs et al., 2018; Fossati et al., 2023), we found that layer 1 NDNF interneurons and ChCs increased their firing in response to shock presentation. Layer 1 NDNF interneurons provide robust, long-lasting, GABA-B receptor-mediated inhibition in cortical circuits (Tamas et al., 2003; Abs et al., 2018). Accordingly, their selective activation strongly suppressed baseline population spiking, and their activity contributed significantly to the control of shock-evoked firing in Fr2. However, the limited population-level effects produced by manipulating VIPR2 interneurons, most of which are ChCs in Fr2, remain puzzling. In particular, inhibiting these cells did not significantly alter shock-evoked neuronal activity. Previous studies have shown that ChCs effectively suppress pyramidal cell spiking (Glickfeld et al., 2009; Veres et al., 2014; Dudok et al., 2021), consistent with our observation that inhibiting these interneurons increased population activity under baseline conditions. One possible explanation for the absence of a significant effect on shock-evoked population activity is that ChCs may excite or depolarize a subset of pyramidal cells, while inhibiting others (Szabadics et al., 2006; Woodruff et al., 2011; Veres et al., 2014), thereby partially offsetting their inhibitory effect. Further experiments will be required to resolve this issue.

Recordings from interneurons in awake mice revealed that shocks could excite, inhibit, or fail to affect cells within each interneuron type. This response diversity differed somewhat from that observed in our juxtacellular recordings. The discrepancy may arise partly from sampling bias because experimenters performing juxtacellular recordings typically sample neurons with relatively high excitability. Another important observation was that inhibiting any given interneuron type during shock delivery increased spiking in some neurons but decreased it in others. These opposing single-cell effects may be explained, at least in part, by the targeting of functionally distinct interneuron populations within each Cre line. For example, in Vip-Cre mice, viral vectors may transduce both disinhibitory VIP interneurons and VIP-expressing basket cells (He et al., 2016; Zhou et al., 2017; Rhomberg et al., 2018). Inhibiting these two functionally distinct VIP-expressing populations would be expected to exert opposing effects on network activity. Even the disinhibitory VIP population appears to be functionally heterogeneous. We found that VIP-CCK interneurons were uniformly but briefly excited by shocks, VIP-ChAT interneurons remained unresponsive, and VIP-Nkx2.1 interneurons responded later and continued firing for longer periods. These findings suggest that VIP-interneuron subtypes receive distinct subcortical inputs conveying salient information to the cortex.

Heterogeneity among the interneuron populations targeted in Cre lines may not be the only explanation for the response diversity observed within individual interneuron types, particularly the opposing effects produced by inhibiting PV interneurons. Previous studies have identified distinct cortical microcircuits composed of pyramidal cells and interneurons that participate in different neuronal operations (Cossell et al., 2015; Lagler et al., 2016; Forro and Klausberger, 2023; Li et al., 2024; Volitaki et al., 2024). Because these functionally segregated microcircuits likely perform different computations and have distinct connectivity patterns (Brown and Hestrin, 2009; Morishima et al., 2011; Kim et al., 2018), the same stimulus, in this case, a mild electrical shock, may evoke opposing responses even among interneurons belonging to the same functional type.

An important question is how aversive stimuli activate interneurons across cortical areas. Previous studies have identified two ascending subcortical systems that are robustly activated by aversive stimuli and can rapidly excite cortical targets. The first originates in the midline thalamus (Zhu et al., 2018; Barsy et al., 2020; Taylor et al., 2021). Through extensive collateralization across cortical regions (Matyas et al., 2018), these glutamatergic projections can rapidly excite both pyramidal cells and interneurons (Hull et al., 2009; Cruikshank et al., 2010; Anastasiades et al., 2018). The second system originates from basal forebrain cholinergic neurons that are strongly activated by aversive stimuli (Hangya et al., 2015). In the neocortex, VIP interneurons are robustly excited through nicotinic acetylcholine receptors during foot shock (Letzkus et al., 2011). Importantly, both ChCs and neurogliaform/NDNF cells express nicotinic acetylcholine receptors(Arroyo et al., 2012; Brombas et al., 2014; Paul et al., 2017; Poorthuis et al., 2018), enabling their rapid excitation during shock delivery. In contrast, PV and SST interneurons are generally reported to lack ionotropic nicotinic acetylcholine receptors (Paul et al., 2017). Based on these findings, we propose that thalamic afferents may broadly excite GABAergic interneurons, whereas fast cholinergic inputs directly activate a more restricted subset, including ChCs, VIP-CCK interneurons, and layer 1 NDNF interneurons, during salient events.

In summary, our results demonstrate that, together with disinhibitory VIP interneurons, PV interneurons and layer 1 NDNF interneurons, which partially overlap with layer 1 NPY-expressing neurogliaform cells, control the initial stage of shock-evoked spike responses, primarily among shock-excited neurons. We propose that placing PV and layer 1 NDNF interneurons alongside disinhibitory VIP interneurons at the center of the early phase of aversive-signal processing may guide future studies aimed at identifying the network alterations underlying pathological cortical function. This expanded circuit framework may help explain abnormal salient-signal processing in psychiatric disorders such as schizophrenia, autism spectrum disorder, and attention-deficit/hyperactivity disorder (Kapur, 2003; Tegelbeckers et al., 2015; Liddle et al., 2016; Godefroid and Wiersema, 2017; Abrams et al., 2019).

## Funding

HUN-REN Hungarian Research Network

NIH R21NS140988

Linda and Jack Gill Foundation of Texas (TX)

IU Research

## Acknowledgments

We thank Éva Krizsán, Erzsébet Gregori and Becca Daye for excellent technical assistance; Drs László Barna and Pál Vági (Microscopy Center at the Institute of Experimental Medicine), Dr. András Kun (Light Microscopy Imaging Center at Indiana University Bloomington) for kindly providing microscopy support. The content is solely the responsibility of the authors and does not necessarily represent the official views of the National Institutes of Health. Research reported in this publication was supported by National Institute of Neurological Disorders and Stroke (NINDS) of the National Institutes of Health under grant number R21NS140988. A total of 35 percent of this research was financed with US federal funds. A total of 65 percent of this research was financed with non-US governmental funds. ChatGPT (OpenAI) was used to assist with language editing. We used Claude Code (Anthropic) to help write the analysis and plotting code and to edit the Figure legends and Materials and Methods. All code was reviewed and re-run by the authors, and all reported values were checked against the analysis output.

## Notes

### Competing Interest Statement

The authors have declared no competing interest.

